# Oncogenome characterization of canine oral squamous cell carcinoma identifies *TP53* and *BRAF* as drivers and nominates *MYC* as a cross-species therapeutic target

**DOI:** 10.64898/2026.12.18.775251

**Authors:** Arly-Camila Armas-Jimenez, Andreas Stephanou, Michael Byron, William P. Katt, Shawna R. Cook, Helia Abdshahzadeh, Franco Guscetti, Christopher P. Champion, Gerald E. Duhamel, Praveen Sethupathy, Enni Markkanen, Jacquelyn M. Evans, Santiago Peralta

## Abstract

Oral squamous cell carcinoma (OSCC) is one of the most common human oral tumors. Despite its prevalence, survival rates have not improved over the last decade, underscoring the need for improved translational models to explore novel therapeutic modalities. Canine oral squamous cell carcinoma (cOSCC) is a naturally occurring and locally invasive epithelial-derived tumor that represents the second most frequently diagnosed oral cancer in dogs. To establish the mutational landscape of cOSCC, we generated whole genome sequencing data from 35 tumor-normal pairs and profiled somatic variants and copy number alterations. *TP53* and *BRAF* emerged as mutually exclusive drivers of cOSCC, with *TP53* mutation status associated with increased tumor mutational burden. The most common somatic alteration was copy number amplification of canine chromosome 13 (CFA13).

Integration with published single nucleus RNA sequencing data revealed that CFA13 amplified tumors exhibited upregulation of *MYC* and its targets. These findings were replicated in an independent cohort of 25 tumors. Preliminary drug screening further supported MYC as a therapeutic target. We observed conserved mutational signatures between canine and human OSCC that have been attributed to UV-light, tobacco smoke exposure, and oxidative damage in human cancers. Germline variants were identified in *FAT1*, which confers predisposition to OSCC in humans, and DNA repair genes such as *NBN*. This work reveals potential environmental and genetic risk factors for cOSCC, as well as cross-species conservation of *TP53* and *MYC* alterations, supporting the translational value of naturally occurring cancers in companion animals.

**SIGNIFICANCE:** In this first comprehensive genomic characterization of cOSCC, commonly mutated genes were identified across humans, dogs, and cats. Potential environmental (UV-light, tobacco smoke, reactive oxygen species) and predisposing genetic risk factors were detected. Studies in canine cell lines support investigation of MYC as a target for therapies across species.

## INTRODUCTION

Oral squamous cell carcinoma (OSCC) is the most common type of human head and neck squamous cell carcinoma (HNSCC), representing ∼90% of all oral tumors in humans (1), and is the 14th most common cancer globally (2). Despite efforts to investigate the molecular mechanisms, the 5-year survival rate remains poor at approximately 50% (3) highlighting the need to explore alternative translational models for development of more effective therapeutic strategies. Canine oral squamous cell carcinoma (cOSCC) is clinically and histologically similar to human OSCC and is the second most common oral malignancy and most prevalent canine oral tumor of epithelial origin (4). This naturally occurring parallel disease process offers an opportunity to investigate molecular drivers and therapies that can inform both human and veterinary oncology (5,6).

In dogs, cOSCC most commonly arises from the gingiva, but can also originate in the palate, lips, tongue, and sublingual area (7). Tumors are more frequently seen in large-breed dogs at an average age of 8 years (7), comparable to the reported human average onset of 62 years (8). Like in humans, depending on the stage of the disease, current standard of care involves *en bloc* excision of the tumor. However, not all cases are eligible for surgery, which can pose technical challenges and lead to complications such as facial disfigurement, dysfunction, and poor life quality (9,10). Radiotherapy and chemotherapy are available for some dogs, including metastatic cases, but these also have adverse effects, including mucositis, leukopenia, inappetence, and bone and skin necrosis (11,12). In humans, a subset of OSCCs (up to ∼25%) are associated with human papilloma viral infection (13–15); however, the contribution of papillomaviruses to cOSCC is unclear (16).

The molecular basis of cOSCC remains poorly defined, hindering development of targeted therapeutic strategies. Transcriptomic studies have revealed upregulation of cancer associated processes including cell cycle, TGFβ signaling, epithelial to mesenchymal transition (EMT), PI3K/AKT and RAS pathways (5,6,17,18). Dysregulation of RAS signaling is common in many human cancers due to driver mutations that lead to pathway hyperactivation resulting in uncontrolled cell proliferation, survival, and tumor growth (19). While next-generation genome sequencing has not yet been performed, we have shown previously that a subset of cOSCC tumors harbor V596E somatic activating mutations in RAF, a member of the RAS pathway (20). In subsequent studies, we found that trametinib, a small molecule inhibitor of MEK (downstream target of RAF), can inhibit the growth of cOSCC cell lines and tumors in xenograft models (21,22). In a clinical trial, trametinib response was observed in 30% of dogs and was primarily effective for tumors harboring *BRAF* p.V596E somatic mutations (22) (analogous to human *BRAF* p.V600E) (23–25); however, targeted therapies remain to be developed for the majority of cOSCC cases.

To determine the landscape of cOSCC somatic alterations and identify therapeutic targets, we performed whole genome sequencing (WGS) of 35 tumor-normal pairs followed by validation in an independent cohort. Effects of copy number alterations on gene expression were investigated in snRNA-seq and confirmed by RT-qPCR. Our findings highlight cross-species conservation of key mutational events and have the potential to guide targeted therapy development to benefit animal and human health.

## RESULTS

### Discovery cohort

The discovery cohort comprised 35 dogs diagnosed with cOSCC, including 18 enrolled in the previous trametinib clinical trial (22). Of these 18 dogs, six were classified as responders, defined as having a post-treatment reduction of at least 25% from their original tumor volume, while 12 non-responders had an exit tumor volume greater than at the initiation of therapy. Canine papillomavirus infection status was unknown. Tissues were collected at the Cornell University Hospital for Animals (n=26) and at the University of Zurich (n=9). Age at diagnosis ranged from 1 to 14 years (median=8 years), and cases represented 25 diverse breeds (Supplementary Table S1). We observed a slight male bias among cases (n=23), which has been described in human OSCC (26), although this did not reach significance in the discovery cohort (p=0.0629). WGS achieved a mean coverage of 50.9X (median 54.4X) and 25.8X (median 22.6X) for tumor and matched normal samples, respectively. After quality control and filtering to remove formalin-fixed paraffin-embedded (FFPE) artifacts, 138,960 somatic variants were retained for further analysis (Supplementary Table S1, Supplementary Fig. S1).

### Mutational signatures consistent with UV light and tobacco smoke exposure identified in cOSCC

To characterize the mutational processes and carcinogenic exposures that shape the cOSCC oncogenome, SNVs were first classified into the six base substitution types (C>A, C>G, C>T, T>A, T>C, T>G). Of these, C>T transitions represented 32.23% of all somatic SNVs (Supplementary Fig. S2A). Six *de novo* signatures were extracted, and three corresponded to COSMIC v3.2 (27) human cancer signatures (Fig. 1; Supplementary Fig. S2B-C, Supplementary Table S2). The tobacco smoking associated signature (SBS4; Fig. 1A), characterized by C>A transversions, was found in 13/35 tumors, and its relative contribution ranged from 10.8-92.8%. The SBS7a signature (Fig. 1B) with a proposed etiology of ultraviolet (UV) light exposure was detected in 16/35 tumors (11.1-93.9% relative contributions). Signature SBS17b with unknown etiology (Fig. 1C) was present in 14/35 tumors (10.5-60.9% relative contributions).

**Figure 1.**
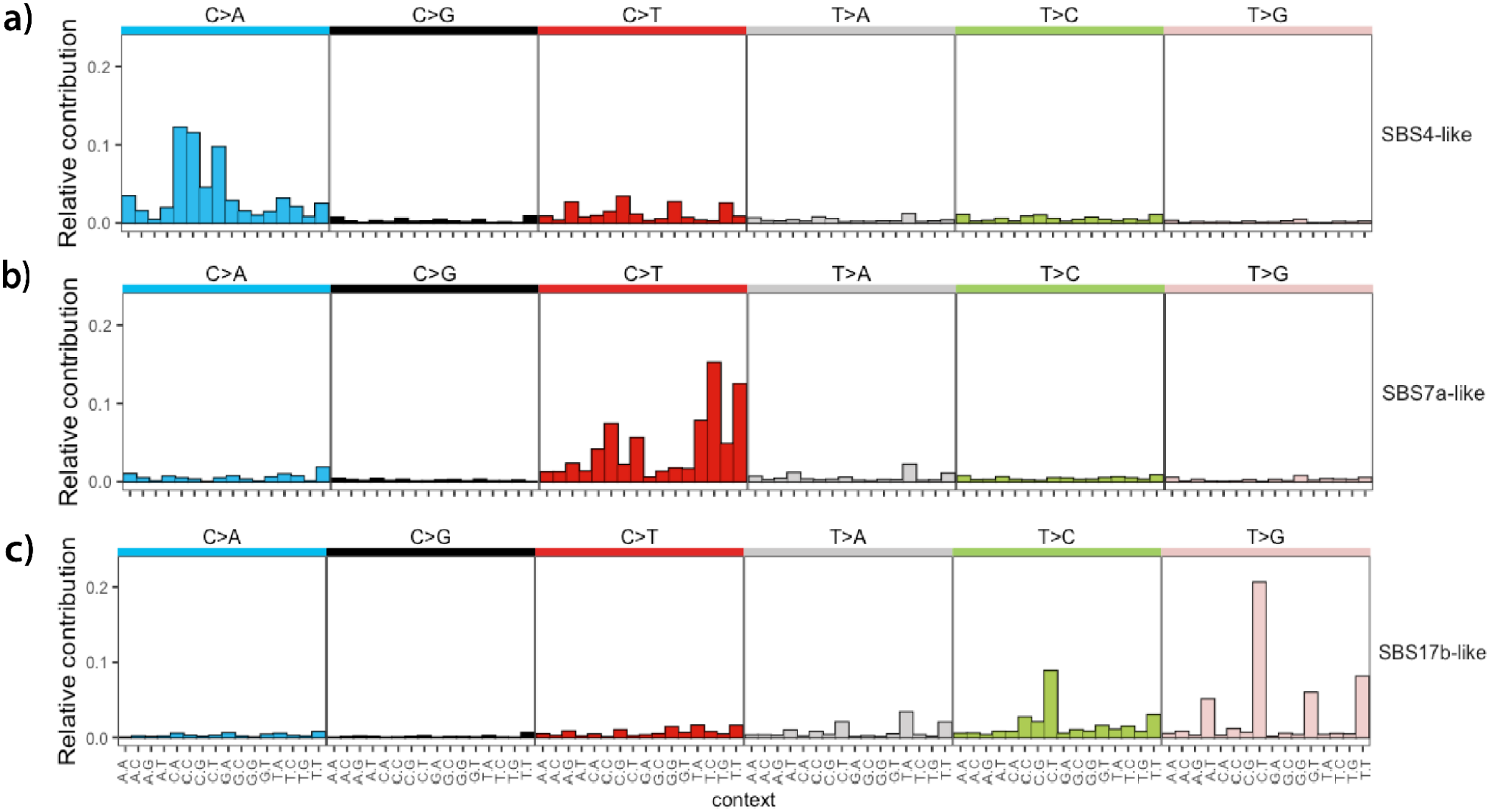
Canine OSCC mutational signatures annotated from COSMIC v3.2 reference database. Proposed etiologies in human cancers include tobacco smoking for SBS4 (A) and UV-light exposure for SBS7a (B). The etiology is largely unknown for SBS17b (C). The x-axis displays the 96 mutation types across their trinucleotide context and the y-axis represents the relative contribution (%) of each context to the mutational signature.

### *BRAF* and *TP53* are mutually exclusive drivers of cOSCC

Among the high-quality somatic variants (n=138,960), 1,037 were identified in coding or splice regions (Supplementary Table S3, Supplementary Fig. S3). Eight genes contained mutations in at least three dogs (Fig. 2). The two most frequently mutated were *BRAF* (9 tumors, q=4.71×10^-8^) and *TP53* (8 tumors, q=5.96×10^-5^). Both were annotated as driver genes by dNdScv (28) due to their significant accumulation of non-synonymous mutations. Specifically in responders, *BRAF* was the only driver gene (q=7.77×10^-4^), whereas *TP53* was the driver in non-responders (q=1.27×10^-4^) (Supplementary Table S4). Mutations in *BRAF* and *TP53* did not co-occur in any tumors, consistent with mutual exclusivity.

**Figure 2.**
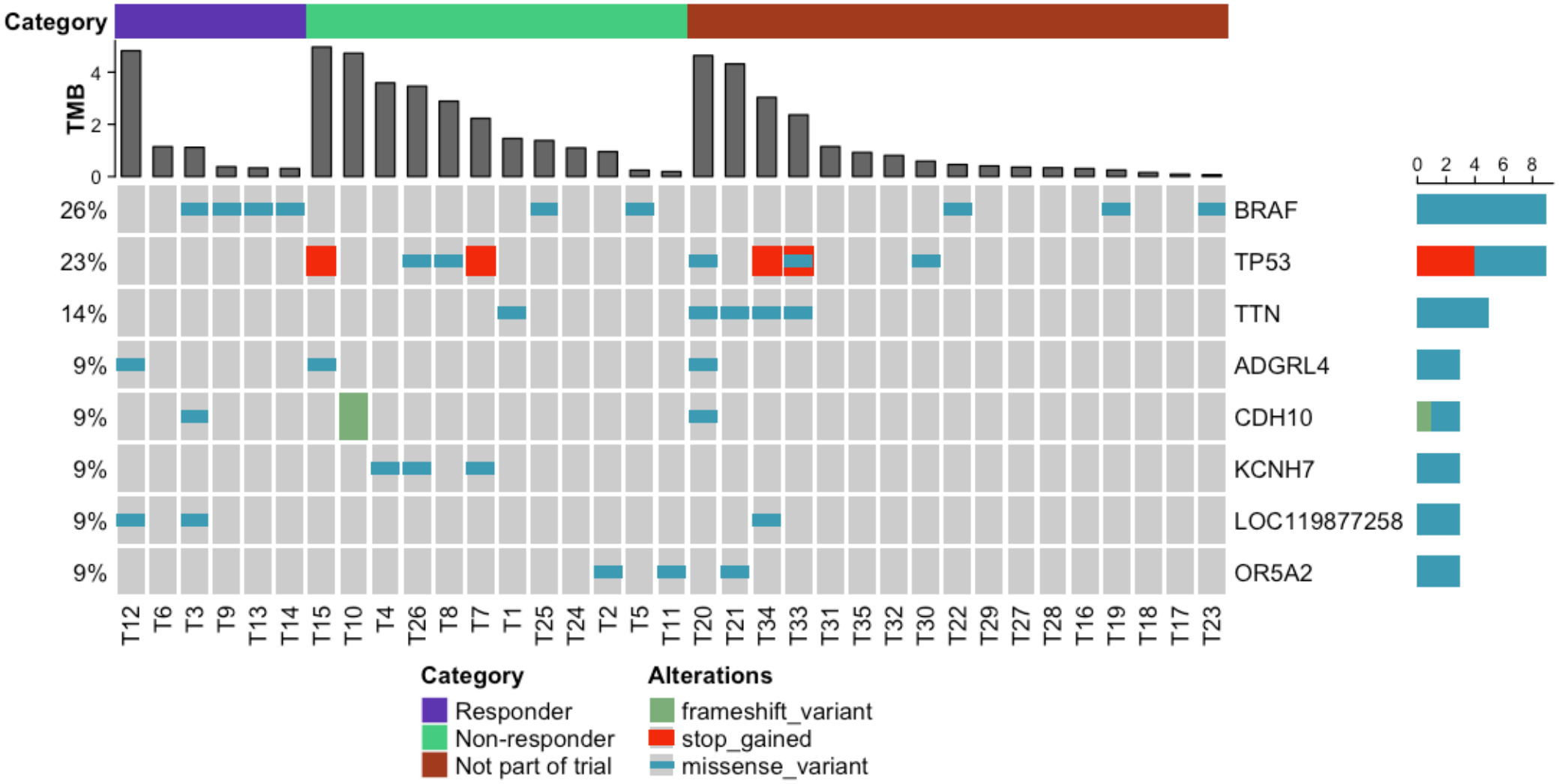
Oncoprint showing the mutational landscape of cOSCC tumors. Mutated genes (rows) found in at least three tumors (columns) are listed on the right. The number of tumors having mutations in each gene are displayed in the bars on the right with percentages on the left. Somatic variants are classified based on their impact on protein function. Samples are ordered by their category in the trametinib clinical trial. Tumor mutational burden (TMB) is plotted per tumor (top bars).

Six out of seven unique *TP53* protein-altering variants occurred within the DNA binding domain (Fig. 3A, Supplementary Table S5). Three tumors possessed the identical stop gain at the human orthologous position R213*. *TP53* mutant tumors displayed significantly higher overall tumor mutational burden (TMB; p=0.00294, 2-sided Wilcoxon rank sum test; Fig. 3B). Across the cohort, TMB ranged from 0.07-4.96 mutations per megabase with an average of 1.58. Manual inspection of the four outlier *TP53* wild-type tumors (T4, T10, T12, and T21 with z-score ≥ 1.69) revealed somatic mutations in DNA repair genes, such as *SETD2*, *RAD54B*, *MSH3*, and *XRCC6*, which could explain their increased mutational burden independent of *TP53* variants. No significant difference was observed in TMB between responders and non-responders (p=0.3355, 2-sided Wilcoxon rank sum test).

**Figure 3.**
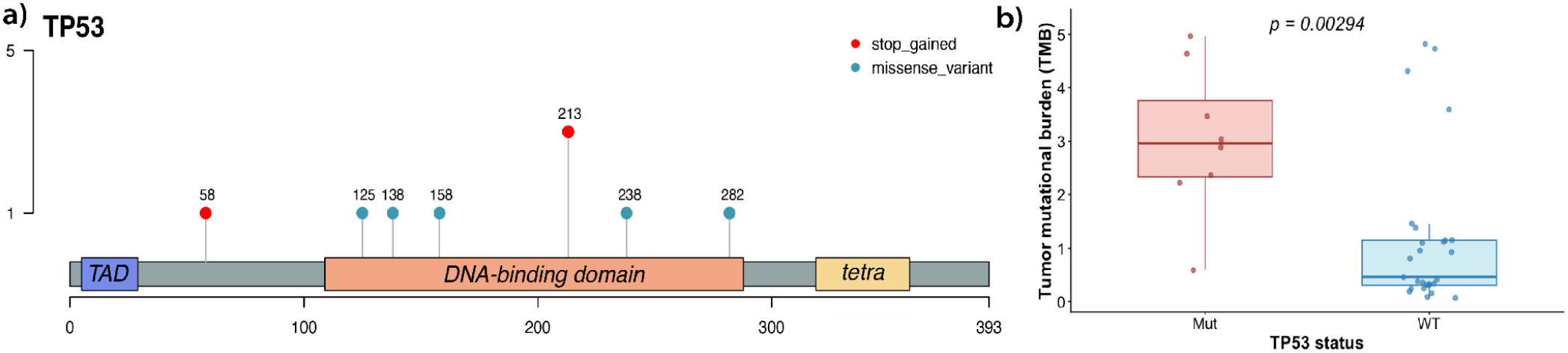
*TP53* somatic variants and impact on TMB. A) Lollipop plot depicting cOSCC mutated positions mapped to their human orthologous positions. Domain annotations correspond to the NP_000537 human protein (TAD: 5-29, DNA-binding domain: 109-299, tetra: 319-359). Stem height (y-axis) represents the number of tumors harboring each mutation. B) Boxplot comparing TMB between *TP53* mutant (n=8, mean=3.02) and wild-type (n=27, mean=1.16) tumors.

### Recurrent chromosome 13 amplifications correlate with *MYC* oncogene overexpression

Copy number analysis identified 24 significant copy number alterations (CNAs), including nine amplifications ranging from 0.024 - 64.29 Mb in length and 15 deletions (0.118 - 39.9 Mb; Fig. 4, Supplementary Table S6, Supplementary Fig. S4). The entirety of CFA13 demonstrated amplification in 45.71% of tumors. Deletion of CFA31 was also observed in 14.28% of tumors. Twenty genes annotated within significant CNAs had a known role in cancer (Table 1).

**Figure 4.**
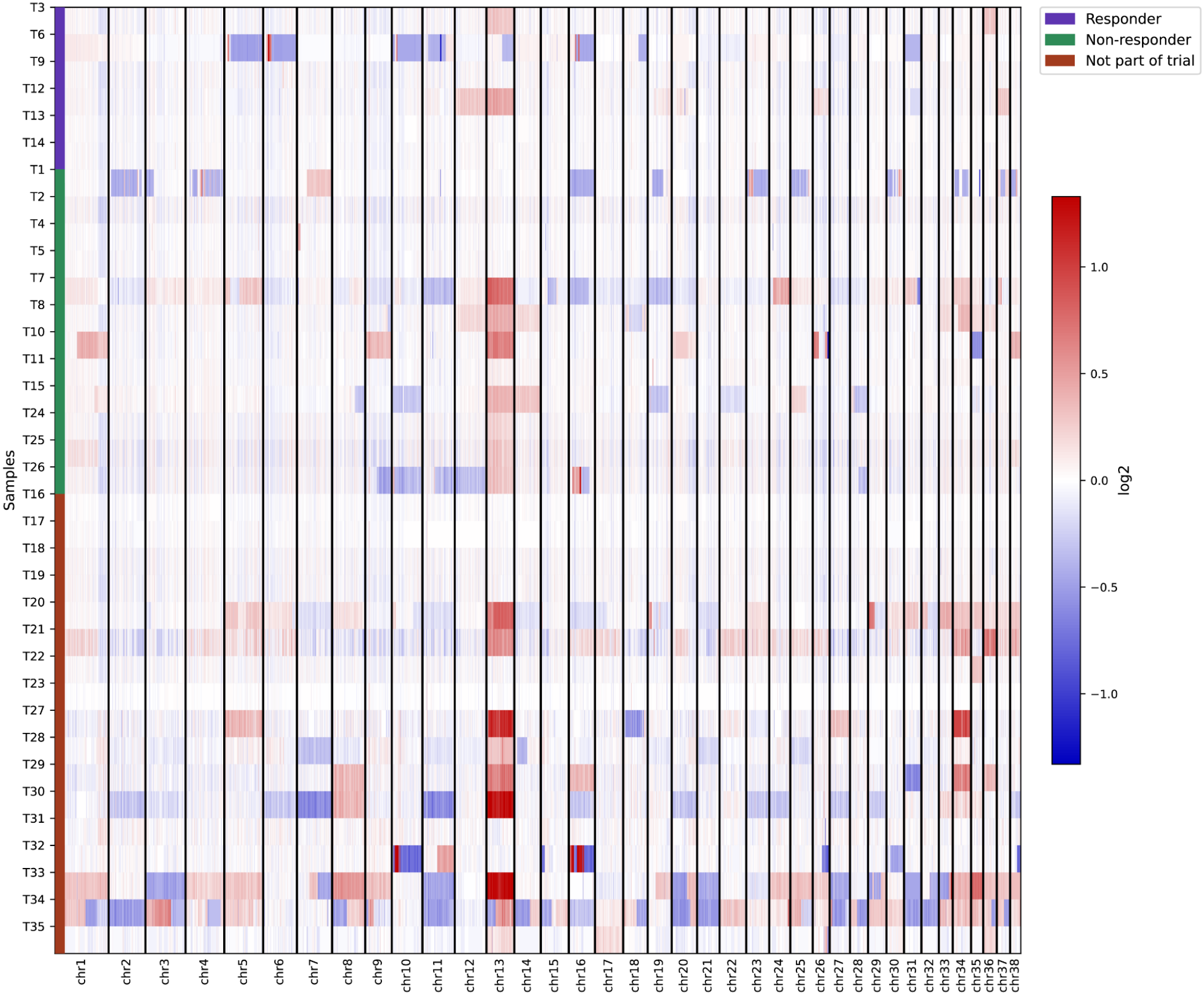
Heatmap displaying copy number alterations profiled across canine chromosomes (x-axis). Scale represents log2 copy number ratios, red indicates copy number gains/amplifications and blue, copy number losses/deletions. Tumors (y-axis) were classified based on their response to trametinib in the clinical trial.

**Table 1.** Genes annotated within significant GISTIC peaks (q < 0.1) that overlap with the COSMIC Cancer Gene Census Tier 1.

| **CNA** | **Peak Limits (CanFam4)** | **Length (Mb)** | **q value** | **N tumors** | **COSMIC Genes** |
|---|---|---|---|---|---|
| Amplification | CFA13:1-64299765 | 64.29 | 6E-12 | 16 | *EIF3E*, *EXT1*, *FIP1L1*, *KDR*, *KIT*, *MYC*, *NDRG1*, *PHOX2B*, *RAD21*, *RECQL4*, *RSPO2*, *UBR5* |
| Deletion | CFA19:42831331-46731256 | 3.89 | 9.7E-08 | 5 | *LRP1B* |
| Deletion | CFA23:14141450-16078942 | 1.93 | 0.05766 | 8 | *TGFBR2* |
| Deletion | CFA26:37790670-38747354 | 0.95 | 0.00024 | 6 | *PTEN* |
| Deletion | CFA31:1-39901454 | 39.90 | 0.05995 | 5 | *OLIG2*, *RUNX1*, *TMPRSS2*, *U2AF1* |
| Deletion | CFA37:18221778-20628321 | 2.40 | 1.3E-05 | 14 | *ERBB4* |

To assess the impact of significant CNAs on gene expression, we analyzed single-nucleus RNA-seq (snRNA-seq) data (29) available for 10 tumors in the discovery cohort (Supplementary Table S7). Only keratinocyte (KC) clusters were evaluated as cOSCC is a tumor of epithelial origin (4). *ERBB4* deletion represented the most frequent copy number loss, but no significant difference in expression per cell type was observed (Supplementary Fig. S5A). *PTEN* has a known tumor suppressor role in HNSCC (30,31) and feline OSCC (32). While it was not significantly downregulated across the three tumors harboring deletions, reduced expression and a higher percentage of cycling tumor cells was observed in the single tumor with a predicted homozygous *PTEN* deletion (T10; Supplementary Fig. S5B-D, Supplementary Table S8). For CFA13 amplifications, the expression of *MYC* and *KIT* was assessed given that both oncogenes are commonly amplified in human cancers (33–36); particularly, *MYC* in human and feline OSCC (32,37). No significant differences in *KIT* expression levels were identified across KCs in tumors with the CNA compared to wildtype, although a trend towards increased expression was observed (Fig. 5A). *MYC* was significantly upregulated in proliferating basal KCs and suprabasal KCs in tumors harboring the CFA13 amplification (Fig. 5B). Additionally, gene set enrichment analysis revealed upregulation of genes associated with *MYC*-related terms, indicating CFA13 amplifications drive *MYC* signaling in cOSCC (Fig. 5C).

**Figure 5.**
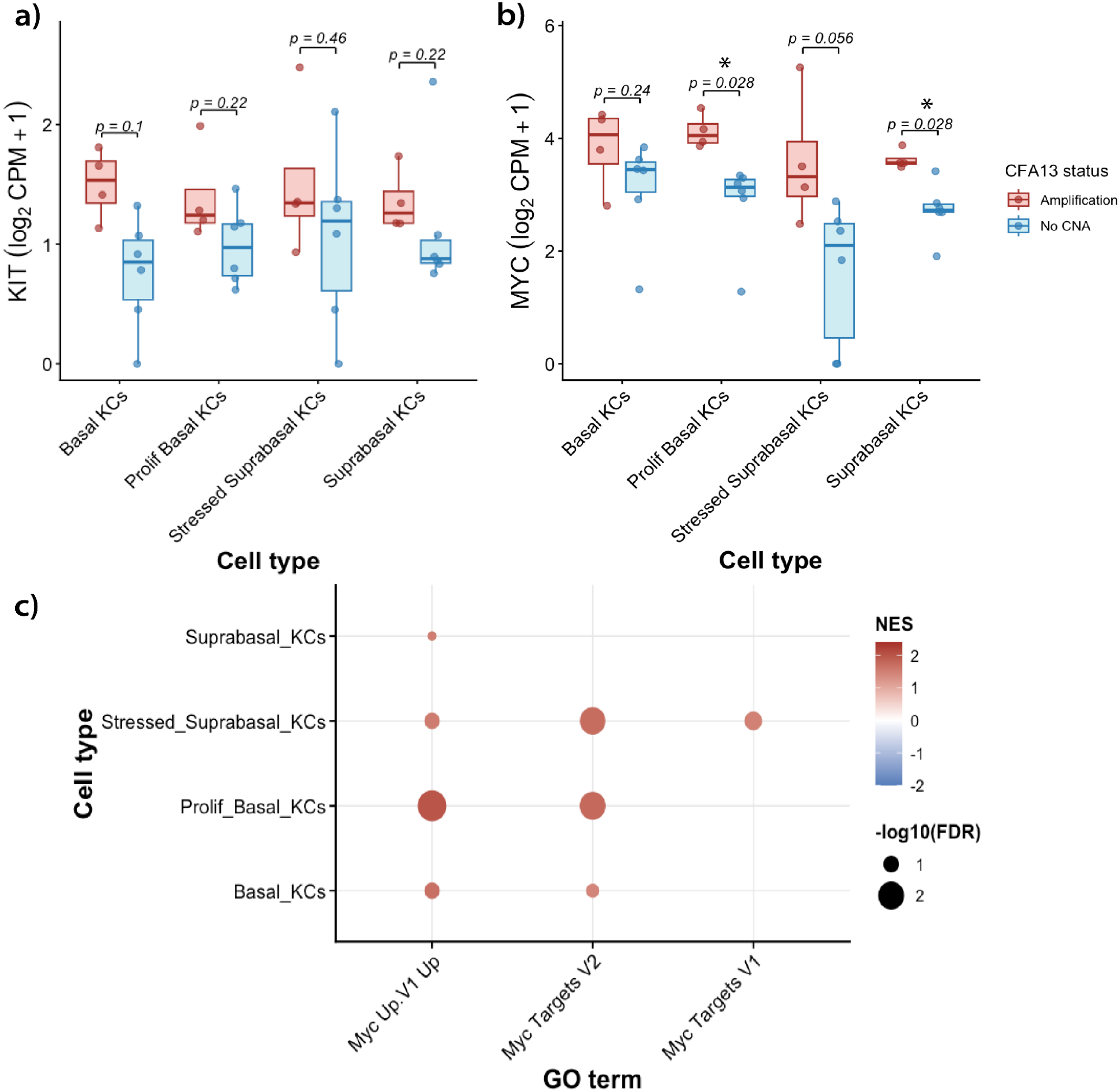
Relationship of CFA13 amplification to gene expression via intersection with snRNA-seq data (29). Comparison of A) *KIT* and B) *MYC* log-normalized expression between tumors with CFA13 amplification (n=4, red) and without amplification (No CNA, n=6, blue). Pairwise comparisons were performed using the 2-sided Wilcoxon rank sum test with Benjamini-Hochberg for multiple test correction. Significance was defined as *p*-adjusted values <0.05. C) Gene set enrichment analysis displaying upregulated *MYC*-related terms when comparing tumors with and without CFA13 amplification.

### Validation cohort genotyping and drug screening support *MYC* as a potential therapeutic target

To validate the recurrence of the major somatic alterations, we established orthogonal genotyping assays. Given that CFA13 amplifications showed a clear impact on the expression of *MYC* and potentially *KIT*, we designed a droplet digital PCR (ddPCR) assay to stratify tumors by oncogene amplification status. This assay was validated using tumor and matched-normal DNA available from 14 samples that also underwent WGS, and of these, six tumors harbored the CFA13 amplification (Supplementary Table S9). Tumor ddPCR copy numbers were positively correlated with the log2 copy number ratios calculated from WGS data for *MYC* (Pearson’s correlation coefficient=0.971, p=8.57× 10⁻⁹), and *KIT* (Pearson’s correlation coefficient=0.969, p=1.18× 10⁻⁸) (Supplementary Fig. S6A). Significant differences in copy number were observed between CFA13-amplified (n=6) and non-amplified (n=8) tumors for both *MYC* and *KIT* (p=6.66 × 10⁻⁴, 2-sided Wilcoxon rank-sum test; Supplementary Fig. S6B) consistent with the WGS-based findings. The ddPCR assay and linear amplicon Nanopore sequencing for *TP53* and *BRAF* were also validated on six FFPE-derived DNA samples corresponding to discovery cohort tumors (Supplementary Table S10).

To better estimate mutation frequency, we genotyped an independent set of tumors (n=25) and cOSCC cell lines (n=5), hereafter: validation cohort. This cohort possessed similar frequencies of *MYC* and *KIT* amplification, as well as *TP53* somatic alteration. *BRAF* p.V596E was only detected in 10% of the validation cohort, compared to 26% of the discovery cohort. In the combined dataset (n=65), *MYC* and *KIT* amplifications were the most frequent alterations, occurring in 46% and 40% of tumors, respectively. These were followed by *TP53* variants in 26% of samples, consisting primarily of missense variants. Finally, the *BRAF* p.V596E mutation was present in 18% of the overall cohort (Fig. 6A, Supplementary Table S10). Notably, in the overall cohort we observed a 2:1 ratio of male to female cases (p=0.0167), as has been reported in human OSCC (26).

**Figure 6.**
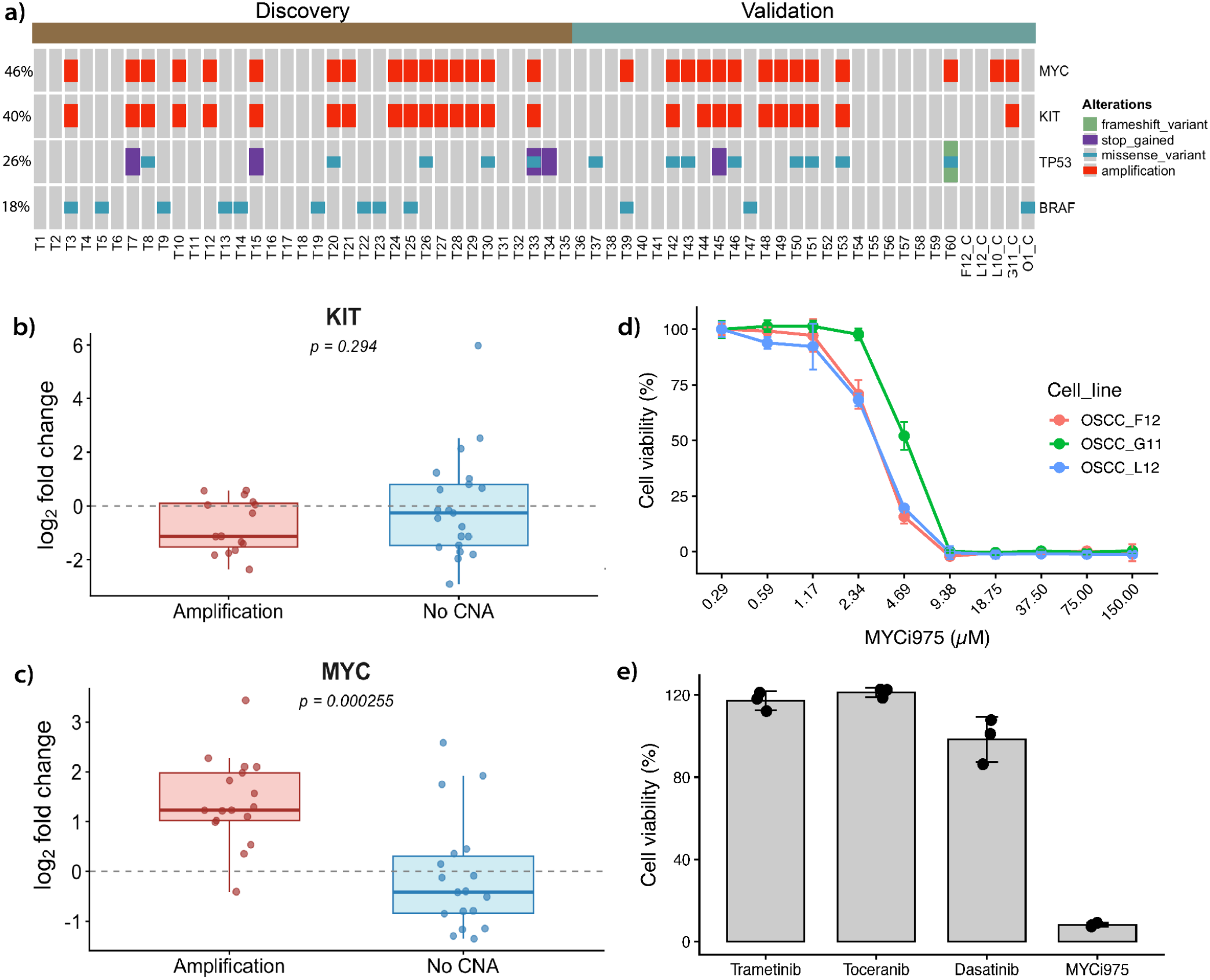
Profiling of recurrently mutated genes and MYCi975 drug screening of cOSCC cell lines. A) Oncoprint showing the frequency (left) of alterations in *MYC*, *KIT*, *TP53*, and *BRAF* (right) across the discovery and validation cohorts. Somatic variants are classified based on impact on protein function and copy number status. Tumor samples were labeled at the bottom as T(number) and patient-derived cell lines as number_C. Boxplots showing RT-qPCR expression data for B) *KIT* and C) *MYC* for 36 tumors (Discovery n=18; Validation n=18) based on their amplification status. D) Evaluation of MYCi975 against three cOSCC cell lines. The reported IC_50_ values against triple-negative breast cancers range from ∼3-8 μM (43), thus all cOSCC cell lines were sensitive within the expected range. E) Cell viability after incubation with PrestoBlue HS for 96 hours for four drugs.

*MYC* and *KIT* expression was further quantified by RT-qPCR across tumors from both cohorts. Consistent with our snRNA-seq analysis, *KIT* expression did not differ between tumors with and without amplification of the oncogene (p=0.294; Fig. 6B), whereas *MYC* was significantly overexpressed in amplified tumors (p=0.000255; Fig. 6C), suggesting *MYC* could serve as a potential druggable node. To test this hypothesis, we selected the small molecule inhibitor MYCi975, which inhibits the MYC/MAX dimerization necessary for MYC transcriptional activity (38). As comparators, we considered trametinib (21,22), toceranib (a multireceptor tyrosine kinase inhibitor with demonstrated anti-tumor effects in dogs (39)), and dasatinib (a tyrosine kinase inhibitor potent against c-KIT and used in several human solid tumors (40)). Three cell lines were available for testing: cOSCC_G11, which shows *MYC* amplification and is derived from a *MYC* amplified tumor (T21), and cOSCC_F12 and cOSCC_L12, which do not possess the *MYC* amplification (Fig. 6A). MYCi975 was effective against all three cell lines (Fig. 6D). As previously demonstrated (21), all three cell lines were highly sensitive to trametinib (Supplementary Fig. S7A). By comparison, both toceranib and dasatinib (Supplementary Fig. S7) showed comparatively low potency in the cOSCC cell lines with IC_50_ values at least an order of magnitude greater than that reported for drug sensitive cells (41,42). For trametinib in particular some cells survived treatment of the drug even at very high concentrations. To determine the full extent of cell death upon treatment with MYCi975, we over-developed the PrestoBlue HS reagent for 96 hours. Of the four inhibitors, only MYCi975 showed complete inhibition of the cells (Fig. 6E). For each of the other inhibitors, enough living cells remained to fully develop the PrestoBlue HS reagent over the time period.

### Germline DNA variants may confer risk to cOSCC

Deleterious germline variants present at ≤10% allele frequency in other dogs (n=3,023) and impacting protein coding or splice regions of cancer-associated genes (COSMIC) were investigated in the matched normal WGS data from the discovery cohort (n=35). In total, 165 variants were identified (Supplementary Table S11). The most frequently altered genes with variants found in at least seven samples included *NBN*, *FANCM*, *NUMA1*, *FAT1*, *FAT4*, and *TRRAP*. Most genes harbored recurrently altered sites (Table 2). No correlation was observed between any germline events and somatic *TP53*, *BRAF*, or CFA13 amplification variants (Supplementary Fig. S8).

**Table 2.** Deleterious germline variants in cancer-related genes.

| Gene | Number of samples | Unique variants |
|---|---|---|
| *NBN* | 11 | 2 |
| *FANCM* | 9 | 2 |
| *NUMA1* | 8 | 4 |
| *FAT1* | 7 | 5 |
| *FAT4* | 7 | 5 |
| *TRRAP* | 7 | 3 |
| *HIP1* | 6 | 2 |
| *AFDN* | 6 | 2 |
| *LRP1B* | 6 | 3 |
| *BCL9* | 5 | 1 |
| *FANCI* | 5 | 1 |
| *MLH1* | 5 | 1 |
| *CIITA* | 5 | 3 |

## DISCUSSION

We present a comprehensive genomic landscape of cOSCC, identifying tumor mutational signatures, recurrently mutated genes and copy number alterations, as well as germline risk variants. These findings reveal cross-species conservation of *MYC* amplification and *TP53* somatic variants in human, feline, and canine OSCC. Additionally, preliminary drug screening of cOSCC cell lines provides support for MYC as a potential therapeutic target.

Mutational signatures associated with UV-light (SBS7a) and tobacco smoking (SBS4) that are commonly found in human tumors (44–46) were identified in cOSCC. Secondhand smoke exposure has been associated with veterinary cancers (47–49), including spontaneous OSCC in the domestic cat (50), but this evidence has been limited to epidemiological studies. Our analysis provides a molecular correlate that demonstrates a mutational pattern consistent with smoke exposure in cOSCC. A subset of canine tumors exhibited SBS17b, a signature found in HNSCC (45,51) and associated with chronic oxidative damage (52) and fluorouracil treatment (53) in other cancers. All canine tumor samples were collected prior to treatment. Oxidative stress has been linked to oral diseases in humans, including periodontitis (54), which has been reported to increase risk for human OSCC (OR = 3.17) (55). However, a direct link between the SBS17 signature and oxidative damage has yet to be established within the oral environment.

*BRAF* p.V596E and *TP53* were significant and mutually exclusive drivers of cOSCC. While common across human cancers (56,57), the analogous position, *BRAF* p.V600E, occurs at very low frequency in human OSCC (58) and has not been identified in feline OSCC (32,59), indicating p.V596E mutations are specific to cOSCC. However, MAPK signaling pathway activation has been described in both human and canine OSCC (17,60,61), suggesting alteration of these pathways is conserved between species although through different mechanisms. We found that *TP53*, a tumor suppressor gene that promotes DNA repair in response to DNA damage and cellular stress, was the second most frequently mutated gene overall in cOSCC. Somatic alterations in *TP53* are found in more than 50% of human cancers (62), especially inactivating variants in the DNA binding domain (63). It has been established as a driver of OSCC in humans (particularly HPV-negative tumors) (64–66) and felines (32,67). Three dogs shared a stop-gain variant at amino acid R201, orthologous to the human cancer hotspot R213 within the DNA binding domain (56). Mutations in *BRAF* and *TP53* did not co-occur in our cohorts. This mutual exclusivity has also been reported in human cancers (68) and recently attributed to an interaction between oncogenic *BRAF* p.V600E and *TP53* that directly inactivates tumor suppression in the absence of genetic mutations in *TP53* (69). TMB was significantly increased in *TP53* mutant cOSCC tumors, consistent with reports in other canine (70) and human (71,72) cancers.

From a therapeutic perspective, some human studies indicate that *TP53* mutant tumors with high TMB respond positively to immunotherapy, potentially due to their predicted high neoantigen load (73,74). Additionally, features of the cOSCC immune microenvironment, including markers of T cell exhaustion (PD-1, CTLA-4), suggest that immunotherapy may benefit affected dogs (6,75). Gilvetmab, an immunotherapeutic drug approved for veterinary cancers (76), may therefore warrant evaluation in cOSCC. Another potential strategy is inhibition of the cyclin-dependent kinases 4 and 6 (CDK4/6), normally repressed by p53-p21 signaling (6,77). The CDK4/6 inhibitor, palbociclib, suppressed proliferation in cOSCC cell lines in a previous study (6). Clinical trials in pet dogs could evaluate the efficacy of these approaches and the potential for resistance, as observed in some human patients (78), to inform treatment for both species.

The most common somatic alteration was CFA13 amplification, observed in nearly half of cOSCC tumors. Recurrent amplifications comprising the entire CFA13 have been described in veterinary cancers (79–84), including 7/12 previously profiled cOSCC (5). CFA13 is homologous to human chromosome arms 8q containing *MYC* and 4q containing *KIT*, which are recurrently amplified in human cancers (33,35,36,85) including OSCC (86–88). Notably, in feline OSCC the syntenic region on chrF2 encompassing *MYC* is also amplified (32,59). No significant differences were observed in *KIT* expression based on tumor copy number status, consistent with previous studies wherein *KIT* overexpression occurred independent of amplification status (34,89–91). In contrast, tumors harboring the CFA13 amplification demonstrated *MYC* upregulation. Although *MYC* has long been considered undruggable, inhibitors blocking the MYC-MAX heterodimer, a complex essential for driving *MYC* oncogenic transcription, have been developed (92). Here, we show that the small molecule inhibitor MYCi975, which is effective in preclinical human cancer models (38,93–96), suppresses proliferation of cOSCC cell lines; however, its safety and efficacy in the clinic has yet to be determined. This work represents one of the first efforts to inhibit MYC in canine cancers and supports further exploration of this therapeutic avenue in human and feline OSCC.

Potential cancer predisposition variants were identified in DNA repair (*NBN* (97,98), *MLH1* (99)), Fanconi anemia pathway (*FANCM* (100), *FANCI* (101)) and cell adhesion (*FAT1* (102), *FAT4* (103)) genes. Particularly, germline variants in *FAT1* (102) and *MLH1* (103,104) confer risk to human OSCC; furthermore, *MLH1* is downregulated in human OSCC tumors (106). *NBN* was the most frequently altered gene in dogs (31.42%) and has also been linked to germline predisposition to human cancers (98), including a report in human OSCC (107). Further studies are needed to determine the pathogenicity of the identified germline variants in dogs; however, their presence suggests that inherited risk alleles, together with environmental exposures, may contribute to cases of cOSCC.

A limitation of this study is that variable tumor purity combined with average sequencing coverage of ∼60X may have hindered detection of low-frequency or subclonal variants. Non-coding somatic events may also play a role and were not investigated herein. Drug screening did not include therapies targeting p53 as no mutant cell lines were available. Additionally, canine papillomavirus infection status was unknown. Future directions include assessment of MYC inhibitors in additional preclinical cOSCC models, as well as combination therapies.

In conclusion, this study highlights the importance of *TP53* and *MYC* in OSCC. The recurrence of these alterations in human, canine, and feline tumors underscores their role in cancer development and positions the dog as a valuable comparative model for studying OSCC. Importantly, our findings may also guide therapeutic avenues targeting these somatic events and their downstream effectors with potential benefits across species.

## MATERIALS & METHODS

### Ethics statement

All tissues were surgically removed in a diagnostic or curative setting with the consent of the owners. Sample collection was approved by Cornell University’s Institutional Animal Care and Use Committee (IACUC), protocols 2023-0034 and 2022-0166. According to the Swiss Animal Welfare Act (Art. 3 c, para. 4), the preparation of tissues in the context of diagnostic or curative surgery on the animal is not considered an animal experiment and therefore does not require an animal experimentation license. The FFPE material was obtained for diagnostic purposes, and its use for research does not require ethical approval in Switzerland in accordance with national and local legislation and institutional requirements.

### Sample collection

For the Cornell cohorts, cases were reviewed by anatomic pathologists CPC or GED to confirm the diagnosis of cOSCC. Oral tumors used in the discovery cohort were collected under general anesthesia at the Cornell University Hospital for Animals using a 6 mm punch biopsy, and then immediately flash frozen (FF) in liquid nitrogen. DNA was extracted from FF tissue samples using the E.Z.N.A Tissue DNA Extraction Kit (Omega Biotek #D3396, Norcross, GA) according to manufacturer’s instructions. Matched germline DNA for each patient was isolated from whole blood using the E.Z.N.A Blood DNA Mini Kit (#D3392, Omega Biotek) according to manufacturer’s instructions. DNA concentration and purity were determined using spectrophotometry on a NanoDrop C (Thermo Scientific). For the validation cohort, DNA was extracted either from FF tumors or archival FFPE scrolls using the OMEGA E.Z.N.A. Tissue DNA Kit.

For the Zurich cohort, cases were retrieved from the diagnostic archive of the Institute of Veterinary Pathology, Vetsuisse Faculty, University of Zurich, Switzerland. All material was archival tissue originally collected for routine diagnostic purposes, and paraffin blocks were stored at room temperature. All cases were reviewed by a nationally certified veterinary pathologist (FG) to confirm the diagnosis of cOSCC. Cases were selected based on the availability of FFPE blocks containing sufficient, well-preserved tumor tissue and adjacent non-neoplastic tissue. Areas for isolation of tumor and non-neoplastic normal tissue were marked by a veterinary pathologist (FG) on an H&E-stained section. Non-neoplastic oral mucosa (comprising epithelium and underlying stroma) was isolated from areas outside of the tumor using 1 mm or 2 mm biopsy punches (Histopathology Ltd., H-7608 Pecs) directly from the FFPE block. Three to nine punches were pooled per normal sample. Tumor tissue was isolated by laser capture microdissection (LCM) in seven cases, while core punching was used in two cases (T32, T33). LCM was performed as previously described (108). In short, 10 µm sections mounted on PEN membrane glass slides (Thermo Scientific) were used to isolate tumor areas with the Arcturus Cellect Laser Capture Microdissection System (Thermo Scientific) according to the manufacturer’s protocol, guided by the consecutive H&E section. Isolation was verified by microscopic examination of the cap and of the excised region. To obtain sufficient DNA, 5 to 13 caps were collected per tumor sample. The membranes with captured tissue were peeled off the caps with sterile blades and forceps and transferred into sterile Eppendorf Safe-Lock tubes and stored at −20 °C until DNA extraction. DNA was extracted with the truXTRAC FFPE DNA Plus Kit – Magnetic Beads (Covaris, PN 520262) according to the manufacturer’s protocol. In brief, LCM membranes or core punches were placed in microTUBE-500 AFA Fiber Screw-Cap tubes with 440 µl DNA Lysis Buffer/Proteinase K mix, and paraffin was emulsified by Adaptive Focused Acoustics on a Covaris focused-ultrasonicator. Samples were digested with Proteinase K at 56 °C for at least 60 min and de-crosslinked at 80 °C for 60 min. DNA was purified with magnetic beads and eluted in 50 µl Buffer BE (5 mM Tris-Cl, pH 8.5). DNA was stored at −20 °C. DNA was quantified with the Qubit 1X dsDNA High Sensitivity Assay Kit on a Qubit 4 Fluorometer (Invitrogen, Thermo Fisher Scientific).

### Whole genome sequencing

For the Cornell cohort, library preparation and WGS were performed at the Cornell Biotechnology Resource Center in two runs. Libraries were prepared using the Quanta Bio sparQ and Frag library prep kit (cat#95194-096). For the first run, PCR-based libraries were prepared and stubby Y-adapters (IDT) were ligated to the fragmented DNA and PCR amplified using UDI TruSeq primers and the HiFi PCR Master mix included with the kit. The second run included PCR-free libraries with unique dual index UMI adapters (NEB #E7876L) ligated to the fragmented DNA. Library quality was checked on an Agilent Fragment Analyzer. PCR-free libraries were individually size selected using a Pippin HT and the molarity determined by digital PCR. PCR-based Truseq libraries were pooled and size selected before final QC and sequencing. All libraries were sequenced on an Illumina Novaseq X (25B flowcell) with paired-end 2 x 150bp reads.

For the Zurich cohort, library preparation and WGS were performed at the Functional Genomics Center Zurich (FGCZ, ETH Zurich and University of Zurich). Genomic DNA libraries were prepared using the NEBNext® Ultra™ II DNA Library Prep Kit (New England Biolabs) with minor modifications. Briefly, DNA was sonicated with a Covaris instrument using settings for a target fragment size of 350 bp. The fragmented DNA was end-repaired and A-tailed, followed by ligation of NEBNext adaptors. Libraries were purified using AMPure XP beads and size selected as appropriate. Adaptor-ligated DNA was PCR-enriched using NEBNext Ultra II Q5 Master Mix with Unique Dual Indices (UDI) primers. Final libraries were purified, quantified using TapeStation (Agilent, Waldbronn, Germany), and assessed for size distribution prior to sequencing. Sequencing was performed in two runs, with cluster generation and sequencing according to the standard Illumina protocols (Illumina, Inc., California, USA). The pilot run (two tumor/normal pairs, four samples) was sequenced on an Illumina NovaSeq 6000 (SP flow cell), and the second run (seven tumor/normal pairs, 14 samples) on an Illumina NovaSeq X Plus (one lane of a 10B flow cell), both paired-end 2 × 150 bp.

Fastq files were aligned to the canine reference genome (CanFam4: UU_Cfam_GSD_1.0_ROSY) using the Whole Animal Genome Sequencing (WAGS) pipeline v1.1.0 (109), which integrates quality control and GATK best practices.

### Somatic variant analyses

Somatic variants were detected using Mutect2 v4.2.0.0 (110) and Strelka v2.910 (111). Mutect2 was run in paired tumor/matched normal mode using the –f1r2-tar-gz argument and including as a germline source variant calls from 3,023 publicly available genomes. BAMs derived from FFPE tissues were processed using the argument –dont-use-soft-clipped-bases = true in Mutect2 as these can generate false positive calls (112). Read counts supporting the reference and alternate alleles were obtained using GetPileupSummaries, then cross-sample contamination was determined using the CalculateContamination function including the -matched and –tumor-segmentation parameters. Prior artifact probabilities were calculated from the f1r2 mutect2 outputs. Contamination estimates, artifact probabilities and the raw mutect2 vcf were processed using FilterMutectCalls for somatic variant detection. In parallel, Strelka was applied in tumor/matched normal mode. Only sites identified by both Mutect2 and Strelka containing the PASS filter were selected for downstream analysis. As the number of somatic variants was significantly higher in FFPE samples compared to FF (Supplementary Fig. S1), storage artifacts were filtered out using SOBDetector v1.0.4 (113), then variants supported by at least five reads over the alternate allele were retained (114). After applying this approach, no significant differences were observed between FFPE and FF samples (Supplementary Fig. S1). Somatic variants were annotated using the Ensembl Variant Effect Predictor (VEP v110.1) program (115).

Tumor mutational burden was calculated as the total number of somatic variants identified per sample divided by the size of the CanFam4 reference genome in Mb, as described previously (80,116). Positions were lifted over to CanFam3 for use in the dNdScv (28) R package (v0.0.1.0) to identify genes harboring driver mutations. A global q-value < 0.1 was applied for statistical significance.

### Identification of mutational signatures

Mutational signatures were defined using the MutationalPatterns (117) R package (v3.14.0). Single nucleotide variants were classified into 96 trinucleotide contexts. *De novo* mutational signatures were extracted using non-negative matrix factorization with 100 iterations and ranks ranging from two to nine signatures. The six signature model was selected because it explained 98.44% of the variance while maintaining high stability (cophenetic correlation = 0.975) and separation between signatures (consensus silhouette score = 0.850). Extracted signatures with cosine similarities ≥ 0.85 were annotated using the COSMIC v3.2 database.

### Copy number alteration analysis

The cnvkit v0.9.12 (118) batch pipeline was implemented for calculating log2 copy number ratios in tumor/normal mode using the following parameters: -m wgs, –annotate with a refFlat file created from the UU_Cfam_GSD_1.0/canFam4 genome assembly. To avoid false positive calls, log2 ratios were recentered to the median using cnvkit call –center median, –drop-low-coverage, –filter ci and alteration events were defined as -t=-1.1, -0.4, 0.3, 0.7 for deletions, losses, gains and amplifications, respectively. Significant amplifications and deletions were identified using GISTIC2 v2.0.22 (119,120) with 0.99 confidence level and implementing a copy number cut-off of 0.4 and q-value < 0.1.

### snRNA-seq analysis

Published cOSCC snRNA-seq data (29) (n=10) were downloaded and restricted to the previously defined epithelial subtypes: Basal KCs, Suprabasal KCs, Proliferating Basal KCs, Stressed Suprabasal KCs, CAA-specific Basal KCs, and CAA-specific Junctional KCs. Raw, unnormalized UMI counts per cell subtype were summed across all cells of a given sample to generate one pseudobulk profile per sample. Genes were retained if they reached at least 10 counts per million (CPM) in at least two samples (20% of samples, capped at three), yielding 8,783 to 9,499 genes per subtype. Differential expression between chromosome 13 amplified (n = 4) and non-amplified (n = 6) tumors (as defined by the WGS analysis) was performed with PyDESeq2 (v0.5.2) using the design ∼ condition with non-amplified tumors as the reference level. Size factors, gene-wise and MAP dispersions, and log2 fold changes were estimated using default settings, outliers were identified by Cook’s distance with refitting enabled, and significance was assessed by Wald test with Benjamini-Hochberg (BH) correction across all tested genes. Genes with an adjusted p value < 0.05 were considered differentially expressed. Shrunken log2 fold changes were computed for effect-size reporting and visualization, while unshrunken Wald statistics were retained for gene set enrichment ranking.

Pre-ranked gene set enrichment analysis (GSEA) was performed per epithelial subtype with GSEApy (v1.1.9). Genes were ranked in descending order by the unshrunken DESeq2 Wald statistic, which incorporates both effect size and its precision; genes with undefined statistics were removed and duplicate symbols collapsed to their first occurrence. Enrichment was tested against the MSigDB Hallmark (H), ontology (C5) and oncogenic signature (C6) collections (v2025.1, human gene symbols; canine genes were matched by shared HGNC-style symbol nomenclature) using 1,000 gene set permutations, a gene set size filter of 15 to 500 genes, and a fixed random seed. Gene sets with an FDR q value < 0.25 were considered significantly enriched. MYC-related terms were aggregated across subtypes and collections by term-name matching, excluding unrelated matches, and summarized as normalized enrichment score (NES) and -log10(FDR).

For *MYC* and *KIT*, sample-level pseudobulk counts were converted to CPM and log2(CPM + 1) within each epithelial subtype. Expression was compared between amplified and non-amplified tumors using a two-sided Wilcoxon rank-sum test per subtype, requiring at least two samples per group, and p-values were corrected across subtypes by the BH procedure. CAA-specific epithelial subtypes were excluded from these comparisons.

### Droplet digital PCR assay

Primers and probes were designed to quantify copy number status of *MYC* and *KIT*, using the *RPP30* gene as a reference gene (Supplementary Table S12). Reactions included 2× ddPCR Supermix for Probes (No dUTP) (Bio-Rad), primers and probes at final concentrations of 900 nM and 250 nM, respectively, 0.5 U of HindIII-HF (New England Biolabs), and 50 ng of input DNA, in a final volume of 22 μL. All ddPCR reactions were performed in duplicate. Droplet emulsions were prepared using the QX200 Droplet generator (Bio-Rad) by transferring 20 μL of ddPCR reactions and 70 μL droplet generation oil (Bio-Rad) to DG8 cartridges (Bio-Rad). Cycling conditions can be found in Supplementary Table S12. PCR products were read on the QX200 droplet reader (Bio-Rad) using the QX Manager software (v2.1.0.25, Bio-Rad). Copy number was defined as the ratio of the target gene concentration (*MYC* or *KIT,* copies/μL) to the reference gene concentration (*RPP30*, copies/μL), times the number of copies of *RPP30* in the canine genome (n=2).

### Validation cohort genotyping

Genotyping assays were performed on an independent cohort of tumors (n=25) and cOSCC cell lines (n=5) not included in the WGS analysis, hereafter: validation cohort. Tumors included nine FFPE and 16 FF samples (Supplementary Table S13). To genotype *TP53* and *BRAF* somatic mutations, primers were designed to capture the *TP53* DNA-binding domain (exons 4-8), as well as the *BRAF* p.V596E hotspot. PCR amplification of FFPE-derived DNA was performed using 2X DreamTaq Green PCR Master Mix (Thermo Scientific) with four sets of primers designed to generate smaller amplicons given that FFPE DNA tends to be fragmented. PCR amplification from FF DNA was performed using 2X Phire Green HS II Master Mix (Thermo Scientific). Primer sequences, amplicon lengths, and cycling conditions are listed in Supplementary Table S14. PCR products were cleaned up using the sparQ PureMag (QuantaBio) or AMPure XP (Beckman Coulter) beads. Cleanup products were sequenced by Eurofins Genomics or Plasmidsaurus using the Oxford Nanopore platform for linear amplicons. Sequencing reads were aligned to the CanFam4: UU_Cfam_GSD_1.0_ROSY reference genome with minimap2 using the -ax map-ont parameter. Genetic variants were genotyped by manual inspection on the Integrative Genome Viewer v2.19.7 (IGV) software. Copy number status of *MYC* and *KIT* was assessed in the validation cohort using the ddPCR assay described above.

### Validation of *MYC* and *KIT* expression by RT-qPCR

RNA was extracted from tumor tissues and cell lines from the discovery and validation cohorts using a TRIzol (Thermo Fisher) phenol-chloroform extraction, according to manufacturer’s instructions. RNA concentration and purity were determined using a NanoDrop One spectrophotometer. RNA (1 µg) was treated with DNase and reverse transcribed into cDNA using the SuperScript IV VILO kit (Thermo Fisher) according to the manufacturer’s instructions; cDNA was stored at -20°C. RT-qPCR was performed using the QuantStudio 3 real-time PCR system and PowerUp SYBR Green master mix (Applied Biosystems). The ribosomal protein L13a (*RPL13A*) was used as a reference gene. Primers for *MYC* and *KIT* were designed using the Primer Express software (Applied Biosystems, version 3.0.1), and *RPL13A* were sourced from Stassen et al (121). (Supplementary Table S15). The total reaction volume was 10 µL: 1 µL (25 ng) of cDNA, 0.2 µL (200 nM; *RPL13A*, *MYC*) or 0.5 µL (500 nM; *KIT*) of forward and reverse primers, 5 µL of SYBR Green master mix, and the remaining volume of nuclease-free water, up to 10 µL. Thermal cycling conditions were initial denaturation and enzyme activation (2 min at 95°C) followed by 40 cycles of denaturation (15 s at 95°C) and annealing/extension (1 min at 60°C). A melting curve was obtained from 60 °C to 95 °C to ensure single product amplification. For each target gene, threshold values (Ct) for each sample were normalized to the mean Ct of *RPL13A* (Supplementary Table S16).

### *In vitro* drug screening

Cell lines were derived as previously described (21) and used at low passage (between passage 5 and 10). All cells were maintained in RPMI-1640 medium (Invitrogen) supplemented with 10% Fetal Bovine Serum (Gibco), in a 5% CO_2_ humidified incubator at 37°C. Cells were dispensed into 96 well tissue culture-treated plates (VWR) at a density of 5,000 cells per well, and allowed to attach overnight, resulting in ∼30-50% confluence. The following day, medium was removed and cells were treated with fresh medium conditioned with the indicated drug: MYCi975 (Sigma Aldrich), trametinib (Cayman Chemicals), toceranib phosphate (VWR), or dasatinib (MedChemExpress). Cells were treated with each drug at assorted concentrations and incubated for six days. Medium was exchanged for fresh, drug-conditioned medium after three days. On the sixth day of treatment, medium was exchanged for fresh medium, and 10% PrestoBlue HS (Thermo) was added followed by incubation for 2 hours. To measure over-exposed reagent, the PrestoBlue HS was instead allowed to incubate with the cells for four days. The highest dose points tested were: 150 μM for MYCi975, 2.5 μM for trametinib, 250 nM for toceranib, and 250 nM for dasatinib (Fig. 6E). Viability was determined using a Tecan Spark plate reader. Readings were taken in absorbance mode, using a wavelength of 570 nm, with 600 nm used as a control, per PrestoBlue HS instructions.

### Germline risk variant analysis

Matched-normal WGS data from the discovery cohort (n=35) were processed for germline variant calling using WAGS (v1.1.0) (109) on the Anvil HPC system (122). All GATK functions within WAGS corresponded to v4.2.3.0. Briefly, gvcfs generated by the GATK HaplotypeCaller function were consolidated into GenomicsDB format for jointcalling using GenotypeGVCFs. Then, functional annotations were assigned with VEP, as implemented in the ManyWAGS pipeline. GVCF files from the 35 normal samples were jointly called with an additional 65 files from unrelated dogs to improve variant calling accuracy (Supplementary Table S17). Only protein coding and splice variants having the PASS flag and biallelic sites were intersected with the COSMIC Cancer Gene Census Tier 1 list. To select high quality variants, the following filters were applied: GQ ≥ 20, DP > 6 and VAF ≥ 0.25. Common variants having allele frequencies > 0.1 in the 3,023 public genome VCF. PhyloP scores were assigned based on the Cactus Alignment & Conservation of Zoonomia Placental Mammals for 241 Species (123) using CanFam4 positions lifted over to the human hg38 genome with GATK LiftoverVCF. For moderate and low impact variants a PhyloP score > 1 threshold was applied to identify potentially deleterious variants. SIFT, CADD and PolyPhen scores were assigned using the lifted over hg38 positions with VEP. Additionally, CanFam4 positions were lifted over to CanFam6 as described above, and these were used for obtaining canine specific SIFT scores with VEP. A variant was considered deleterious if it was annotated as high impact by VEP. For moderate impact variants, these were retained if they met at least two of the following criteria: (a) human SIFT prediction of deleterious or deleterious_low_confidence; (b) human PolyPhen prediction of probably_damaging; (c) human CADD score > 20; or (d) CanFam6 SIFT prediction of deleterious or deleterious_low_confidence. For splice region variants annotated as low impact by VEP, only those with a human CADD score > 20 were retained.

## ACKNOWLEDGEMENTS

We thank the dogs and owners who participated in the study. We are grateful to the Genomics Facility (RRID:SCR_021727) of the Biotechnology Resource Center of Cornell Institute of Biotechnology for library preparation and sequencing. We thank the Functional Genomics Center Zurich (FGCZ), ETH Zurich and University of Zurich, for library preparation and sequencing. We thank Drs. Steven Friedenberg and Jonah Cullen for providing the 3,023 genome VCF used as a source of population germline variants. Generative artificial intelligence (Claude, Copilot) was used to improve the clarity and readability of the manuscript; the authors reviewed all edits and take full responsibility for the final content. This work was supported in part by the Swiss National Science Foundation (Grants no. 10004833 and 10002567 to EM), the OPO-Stiftung (FG), the Albert C. Bostwick Foundation (JME), and private donations (SP). This material is based upon work supported by the Cornell Richard P. Riney Canine Health Center Research Grants Program, a grant made available to the College of Veterinary Medicine, Cornell University (WPK & SP).

## DATA AVAILABILITY STATEMENT

The raw sequencing data generated in this study will be publicly available in the NCBI Sequence Read Archive under bioproject PRJNA1580888 upon publication.

## AUTHORS’ CONTRIBUTIONS

ACAJ: Investigation, formal analysis, visualization, data curation, writing - original draft

AS: Formal analysis, visualization, writing - original draft

MB: Investigation, resources, writing - original draft

WPK: Conceptualization, investigation, formal analysis, resources, visualization, funding acquisition, writing - original draft

SRC: Data curation, writing - review & editing

HA: Investigation, resources, writing - review & editing

FG: Investigation, funding acquisition, writing - review & editing

CPC: Investigation, writing - review & editing

GED: Investigation, writing - review & editing

PS: Funding acquisition, supervision, writing - review & editing EM: Resources, funding acquisition, writing - review & editing

JME: Conceptualization, supervision, project administration, funding acquisition, writing - original draft SP: Conceptualization, resources, funding acquisition, writing - review & editing

## SUPPLEMENTAL FIGURE AND TABLE LEGENDS

**Figure S1. Comparison of tumor mutational burden (TMB) by sample storage method (Fresh Frozen vs. FFPE).** Before artifact filtering (left) and after removal of FFPE-associated artifacts using SOBDetector and selecting variants supported by at least five alternate reads (right). Significance (p < 0.05) was determined using a 2-sided Wilcoxon rank sum test.

**Figure S2. Mutational signature analysis.** A) Bar plot showing the relative contribution of each point mutation. B) Signatures reconstructed *de novo* (n=6) by non-negative matrix factorization. Relative contribution depicted on the y-axis with the 96 trinucleotide contexts in the x-axis. C) Relative contribution of each signature (y-axis) per sample (x-axis).

**Figure S3. Oncoprint of the cOSCC mutational landscape.** Genes mutated in at least two samples (n=56) are listed on the right with the bar showing the number of tumors harboring mutations per gene (percentage shown on the left). Somatic variants are classified and color coded based on their impact on protein function. Samples are ordered by trametinib clinical trial category. Tumor mutational burden per tumor is shown in the top bar graph.

**Figure S4. Significant copy number deletions (A) and amplifications (B) identified by GISTIC2.** Canine chromosomes are shown in the y-axis. Q-values (bottom) and G-scores (top) are plotted on the x-axes. Significant peaks are indicated on the right.

**Figure S5. Assessment of *PTEN* deletions on gene expression via intersection with snRNA-seq data.** Comparison of A) *ERBB4* and B) *PTEN* log-normalized expression between tumors possessing the deletion (Del, in blue) and wild-type (WT, in grey) across keratinocyte clusters (KCs). Pairwise comparisons were performed using the 2-sided Wilcoxon rank sum test with Benjamini-Hochberg for multiple test correction. Significance was defined as p-adjusted values <0.05. C) *PTEN* log-normalized expression in the tumor epithelium compared to the tumor microenvironment (TME) per tumor. D) Percentage of tumor cells in the S/G2M phase for each sample.

**Figure S6. Copy number quantification of *MYC* and *KIT* via ddPCR.** A) Scatterplot showing the Pearson correlation between ddPCR copy number (x-axis) and WGS log2 copy number ratio (y-axis). B) Boxplots comparing the Δ copy number (tumor – normal) between tumors harboring CFA13 amplifications (red) and no copy number alteration (blue). Significance (p < 0.05) was determined using a 2-sided Wilcoxon rank sum test.

**Figure S7. cOSCC drug screening.** Cells were incubated with the indicated amount of drug (x-axis) A) trametinib, B) toceranib, C) dasatinib for 6 days. Cell viability was then determined by incubating the cells with PrestoBlue HS for two hours.

**Figure S8. Deleterious germline variants in cancer genes.** Genes mutated in at least two samples (n=54) are listed on the right with the bar showing the number of samples harboring mutations per gene (percentage shown on the left). Germline variants are classified and color coded based on their impact on protein function. Trametinib clinical trial category, as well as *BRAF*, *TP53* and CFA13 amplification status per sample can be found along the top.

**Table S1.** Canine OSCC discovery cohort metadata, number of somatic variants, and TMB. **Table S2.** Relative contributions of identified mutational signatures per tumor. Signatures were annotated based on the cosine similarity cut-off value of ≥0.85 and were considered present in a sample (N_sample column) when contribution values were ≥ 0.1 (highlighted in green).

**Table S3.** Somatic variants annotated within coding or splice regions.

**Table S4.** Outputs from dNdScv to identify significant accumulation of non-synonymous mutations across all tumors, n=35. The q-values are also reported for responders (n=6) and non responders (n=12) analyzed individually.

**Table S5.** Somatic variants impacting the tumor suppressor gene *TP53*.

**Table S6.** Significant copy number alterations identified by GISTIC.

**Table S7.** Tumors with WGS and matched snRNA-seq data and their CNA status.

**Table S8.** Per tumor copy number estimates (CNVkit) of COSMIC genes annotated within significant CNAs (GISTIC2). Copy number gains are shown in red with losses in blue.

**Table S9.** *MYC* and *KIT* ddPCR results for tumor-normal pairs run in duplicate.

**Table S10.** Genotyping results of *TP53*, *BRAF*, *MYC* and *KIT* in the validation cohort. *TP53* and *BRAF* variants were annotated using VEP. Oncogenes were considered amplified when their mean copy number values were ≥ 2.5.

**Table S11.** Deleterious germline variants identified in the discovery cohort impacting cancer genes.

**Table S12.** ddPCR primers, probes and cycling conditions for *MYC* and *KIT*.

**Table S13.** Metadata information for the validation cohort.

**Table S14.** Validation cohort genotyping primers and cycling conditions for *TP53* and *BRAF*.

**Table S15.** Validation cohort RT-qPCR primers.

**Table S16.** RT-qPCR results expressed as mean CT values obtained for *RPL13A*, *MYC*, and *KIT*.

**Table S17.** Publicly available genomes (n=65) included for jointcalling.

