## Supplemental Figures for "Oncogenome characterization of canine oral squamous cell carcinoma identifies *TP53* and *BRAF* as drivers and nominates *MYC* as a cross-species therapeutic target"

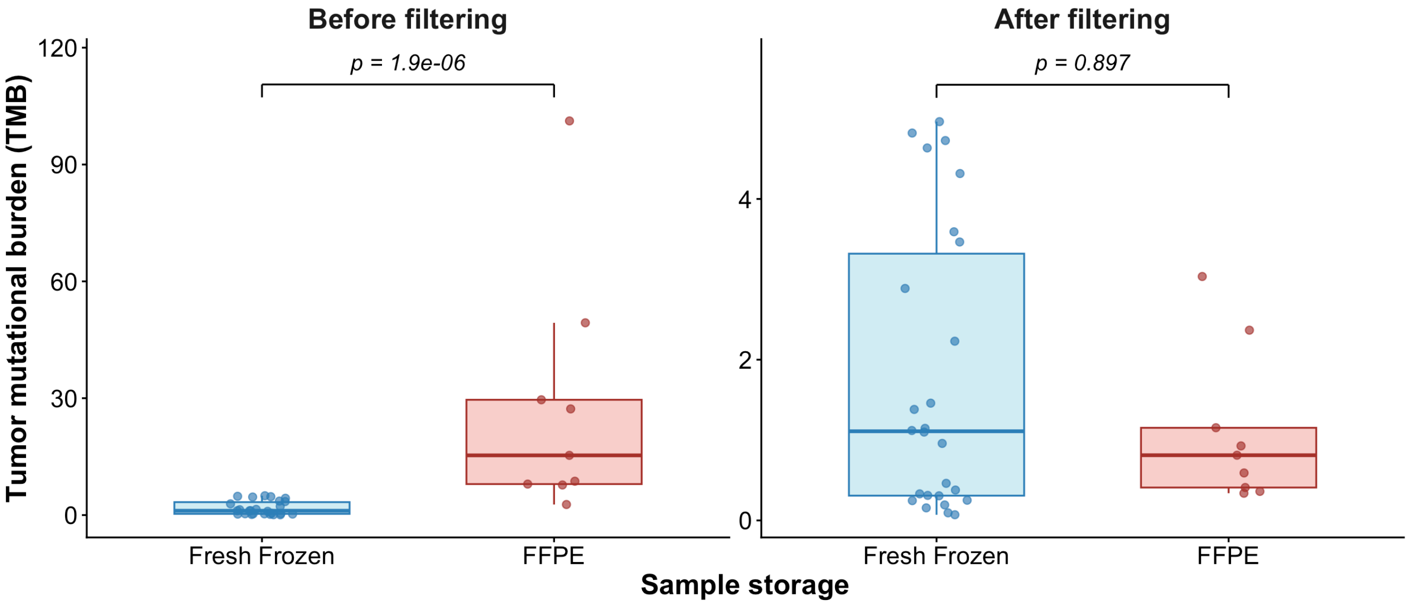


**Figure S1. Comparison of tumor mutational burden (TMB) by sample storage method (Fresh Frozen vs. FFPE).** Before artifact filtering (left) and after removal of FFPE-associated artifacts using SOBDetector and selecting variants supported by at least five alternate reads (right). Significance ($p < 0.05$) was determined using a 2-sided Wilcoxon rank sum test.

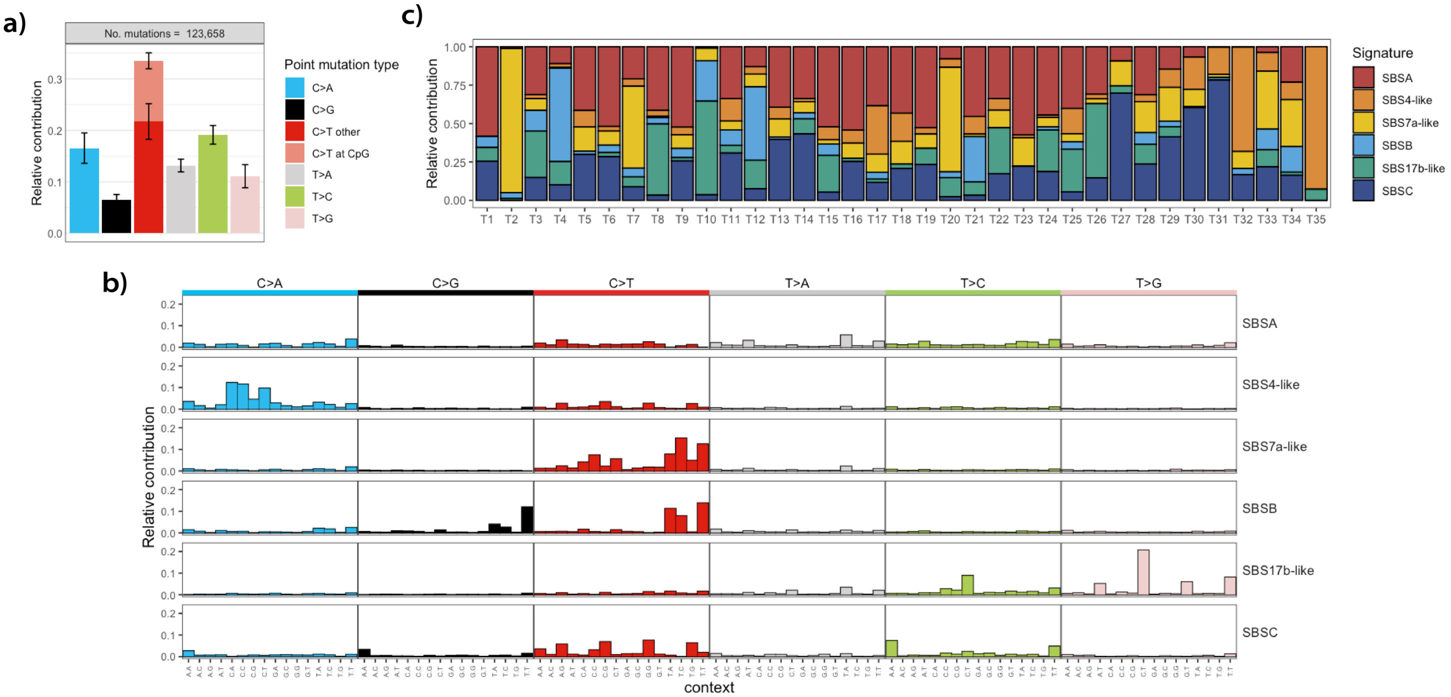


**Figure S2*.* Mutational signature analysis.** A) Bar plot showing the relative contribution of each point mutation. B) Signatures reconstructed *de novo* (n=6) by non-negative matrix factorization. Relative contribution depicted on the y-axis with the 96 trinucleotide contexts in the x-axis. C) Relative contribution of each signature (y-axis) per sample (x-axis).

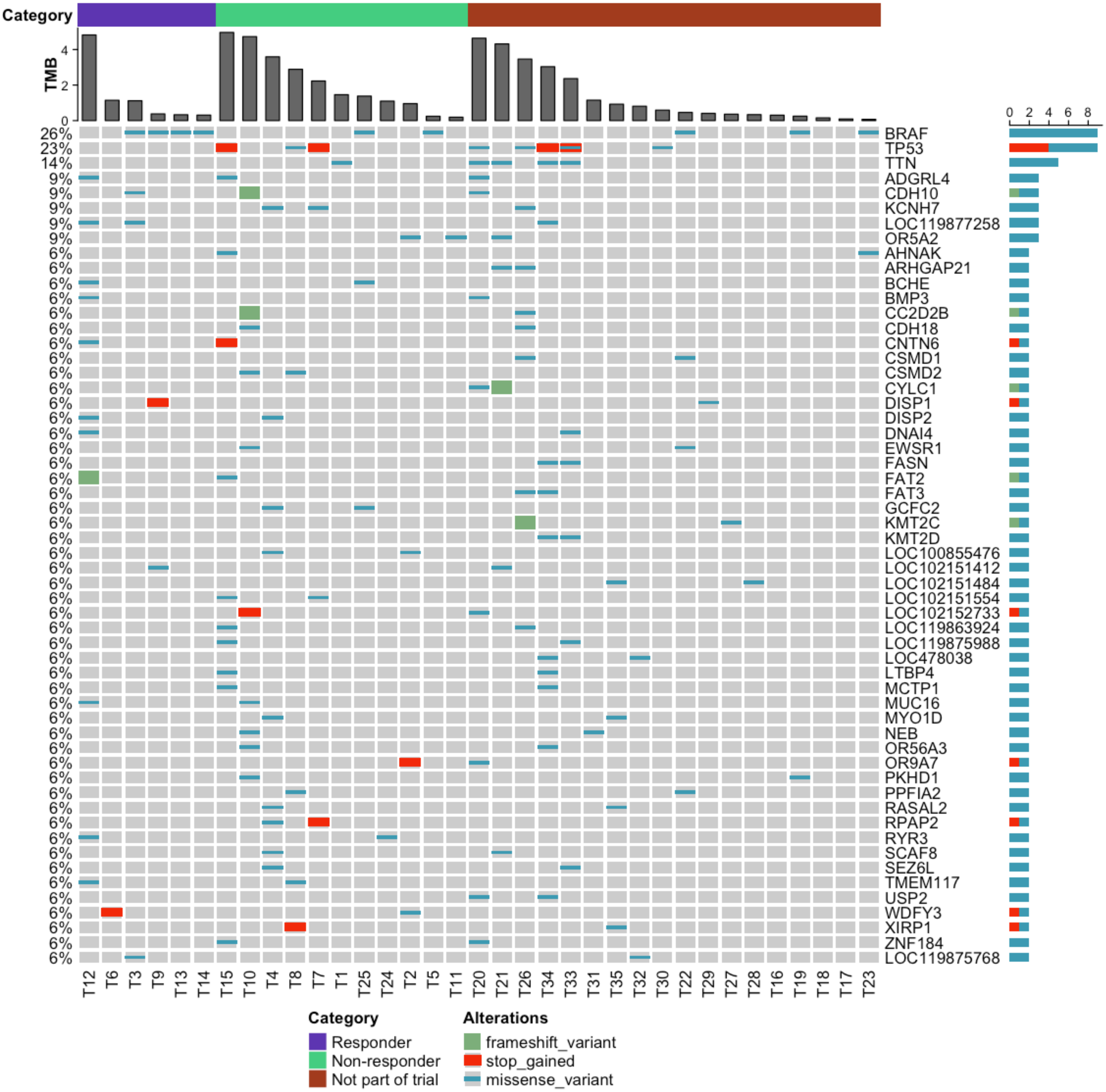



**Figure S3. Oncoprint of the cOSCC mutational landscape.** Genes mutated in at least two samples (n=56) are listed on the right with the bar showing the number of tumors harboring mutations per gene (percentage shown on the left). Somatic variants are classified and color coded based on their impact on protein function. Samples are ordered by trametinib clinical trial category. Tumor mutational burden per tumor is shown in the top bar graph.

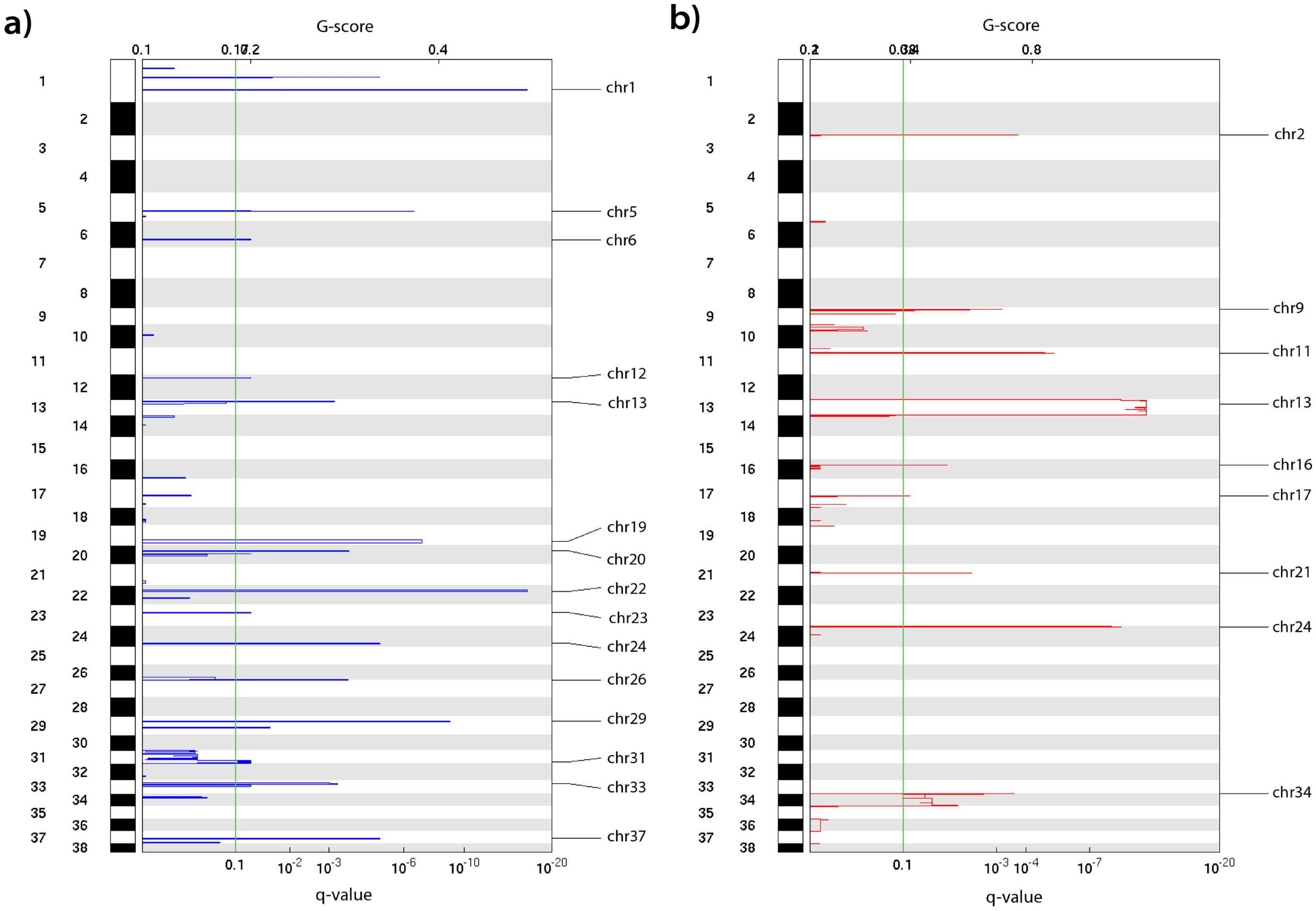


**Figure S4. Significant copy number deletions (A) and amplifications (B) identified by GISTIC2.** Canine chromosomes are shown in the y-axis. Q-values (bottom) and G-scores (top) are plotted on the x-axes. Significant peaks are indicated on the right.

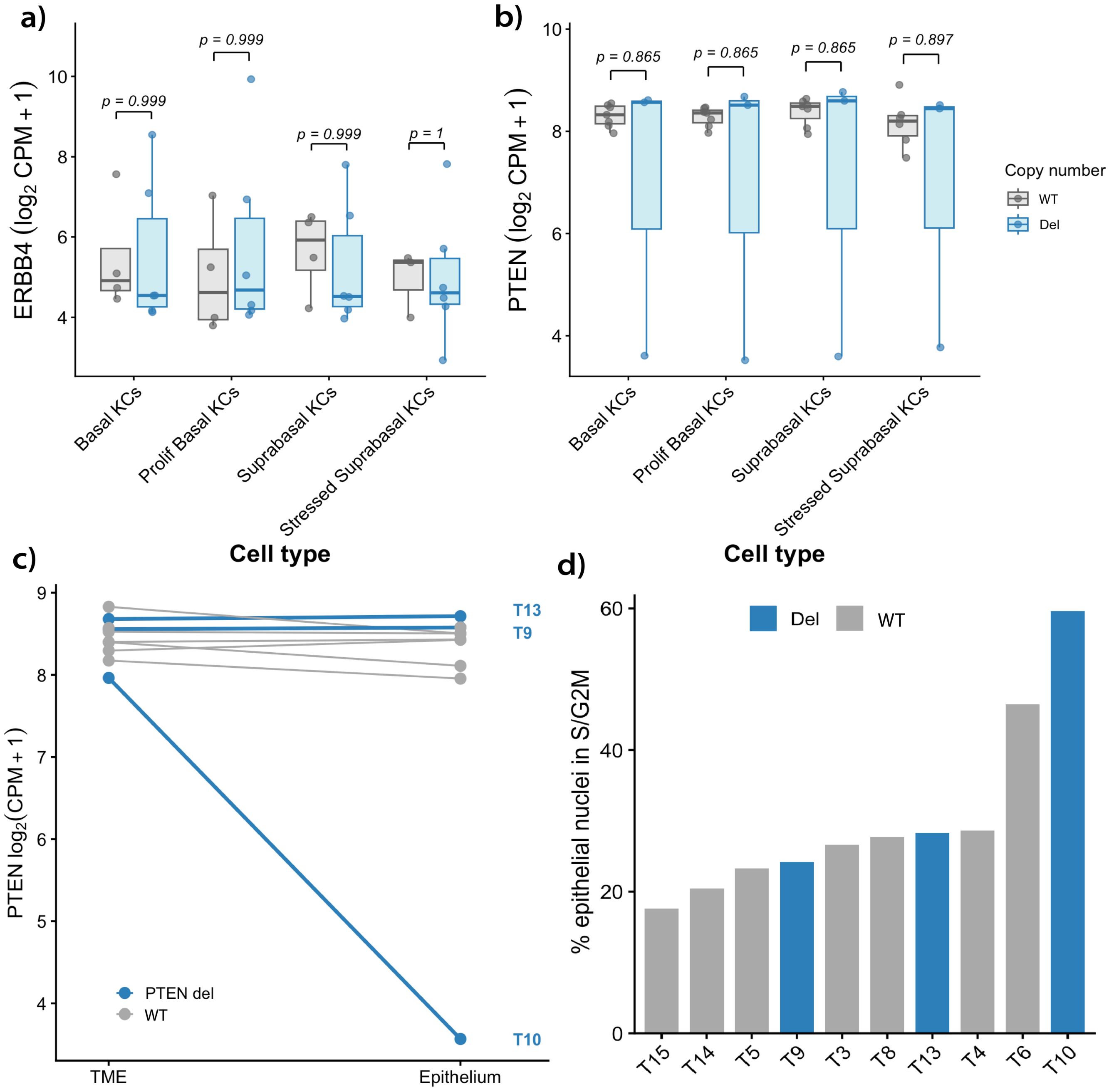


**Figure S5. Assessment of *PTEN* deletions on gene expression via intersection with snRNA-seq data.** Comparison of A) *ERBB4* and B) *PTEN* log-normalized expression between tumors possessing the deletion (Del, in blue) and wild-type (WT, in grey) across keratinocyte clusters (KCs). Pairwise comparisons were performed using the 2-sided Wilcoxon rank sum test with Benjamini-Hochberg for multiple test correction. Significance was defined as p-adjusted values <0.05. C) *PTEN* log-normalized expression in the tumor epithelium compared to the tumor microenvironment (TME) per tumor. D) Percentage of tumors cells in the S/G2M phase for each sample.

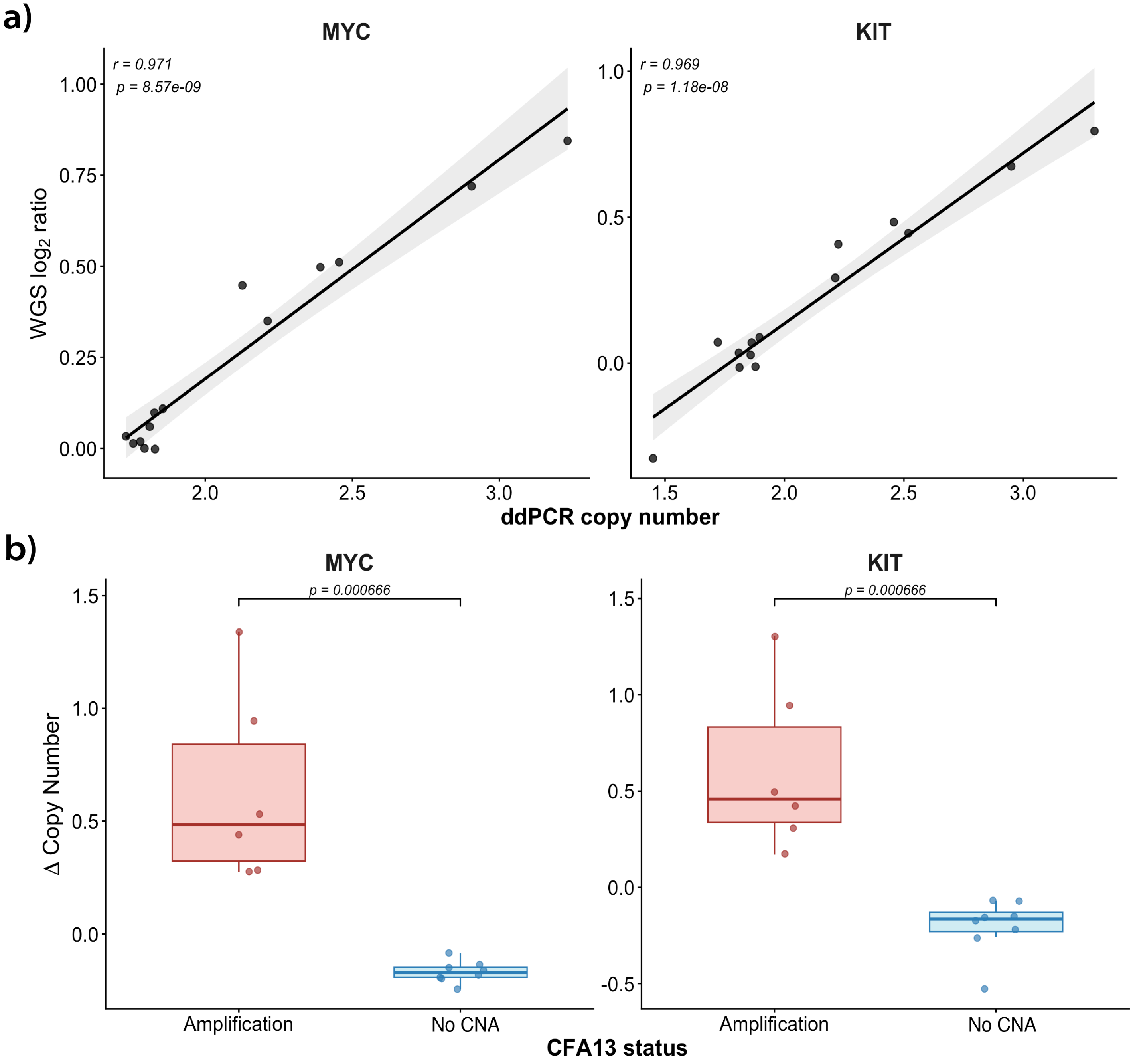



**Figure S6. Copy number quantification of *MYC* and *KIT* via ddPCR.** A) Scatterplot showing the Pearson correlation between ddPCR copy number (x-axis) and WGS log2 copy number ratio (y-axis). B) Boxplots comparing the Δ copy number (tumor – normal) between tumors harboring CFA13 amplifications (red) and no copy number alteration (blue). Significance ($p < 0.05$) was determined using a 2-sided Wilcoxon rank sum test.

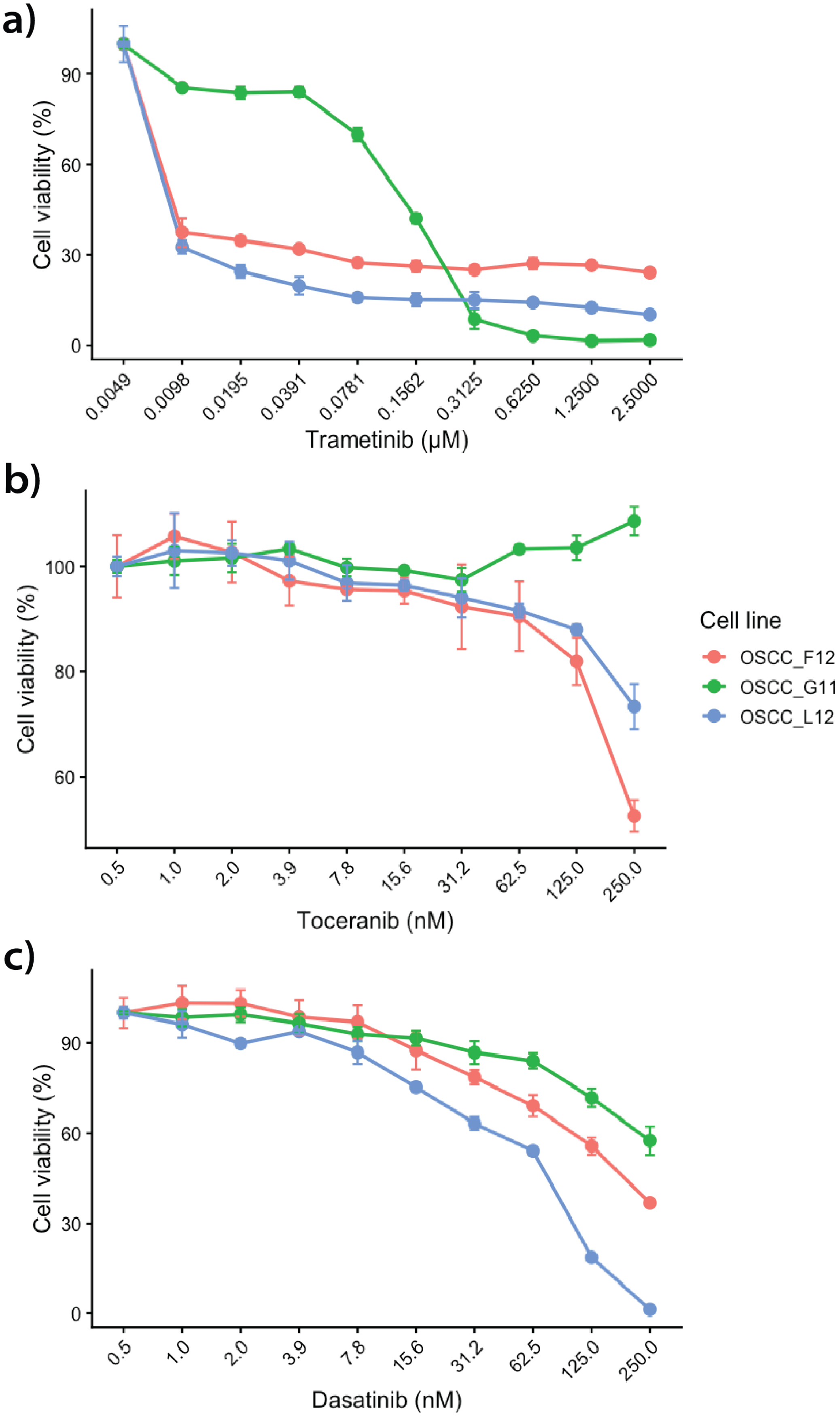



**Figure S7. cOSCC drug screening.** Cells were incubated with the indicated amount of drug (x-axis) A) trametinib, B) toceranib, C) dasatinib for 6 days. Cell viability was then determined by incubating the cells with PrestoBlue HS for two hours.

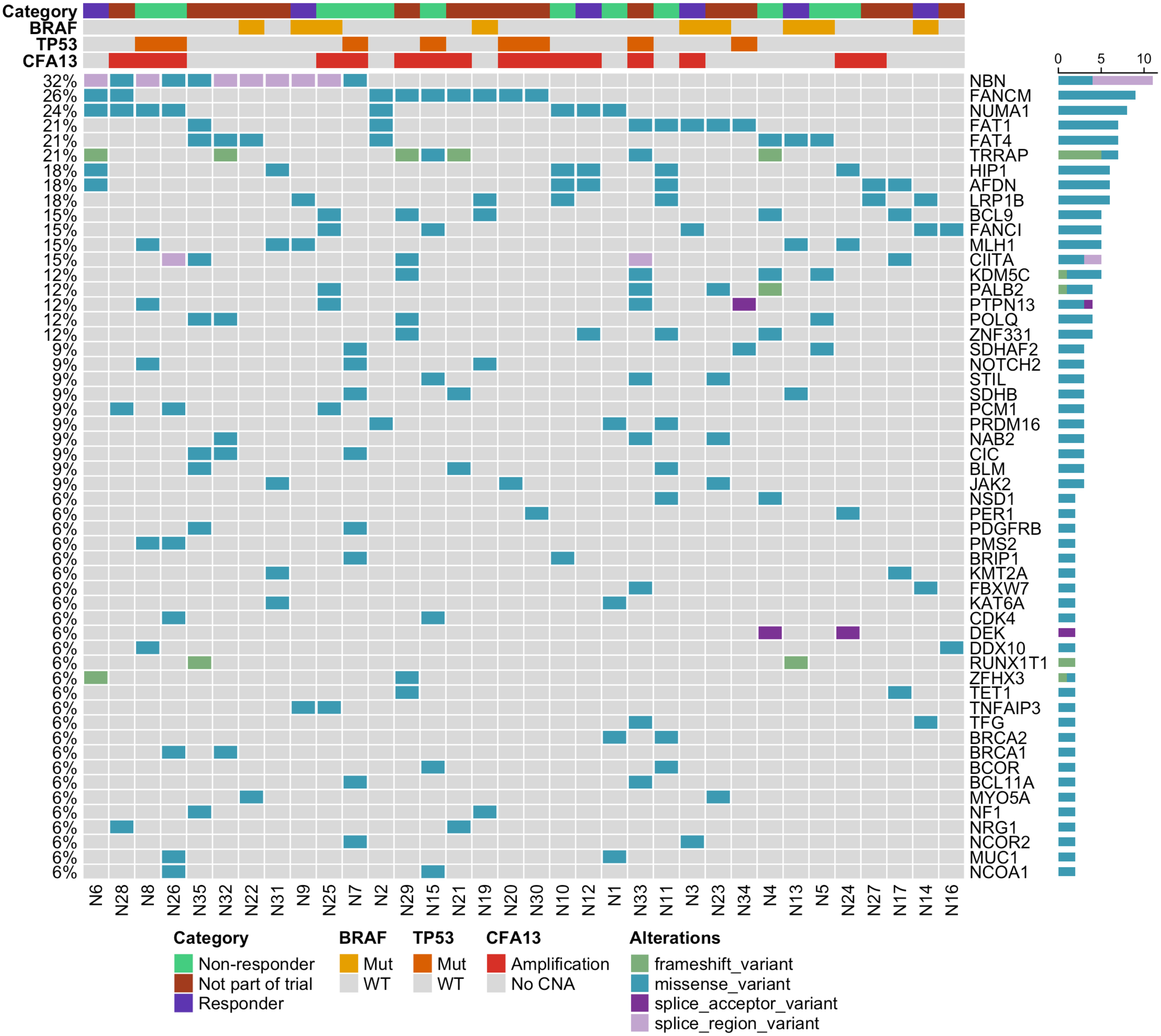



**Figure S8. Deleterious germline variants in cancer genes.** Genes mutated in at least two samples (n=54) are listed on the right with the bar showing the number of samples harboring mutations per gene (percentage shown on the left). Germline variants are classified and color coded based on their impact on protein function. Trametinib clinical trial category, as well as *BRAF*, *TP53*, and CFA13 amplification status per sample can be found along the top.
